# Challenges and Alternatives of cel-miR-67-3p Mimic as Reporter of miRNA Delivery Assays. Validation of a Custom Scrambled Oligonucleotide as New Transfection Control

**DOI:** 10.64898/2026.12.02.770746

**Authors:** Rodrigo M. Maza, Manuel Nieto-Díaz, Francisco José Rosado Valero, Teresa Muñoz-Galdeano, Pablo Ruiz-Amezcua, David Reigada

## Abstract

MicroRNA (miRNA)-based therapies hold substantial promise for treating central nervous system disorders, including traumatic spinal cord injury (SCI), by modulating complex gene expression networks. However, developing effective non-viral delivery platforms requires reliable reporter controls capable of tracking exogenous miRNA delivery without interference from endogenous transcripts. Although the *Caenorhabditis elegans* miRNA mimic cel-miR-67-3p is widely employed as a negative control in mammalian studies, its performance as a direct delivery reporter in neural models has not been thoroughly established. In this study, we evaluated the specificity of cel-miR-67-3p detection across mammalian cell lines (N2a, HeLa, C6, and PC12) and rat spinal cord tissue using RT-qPCR and fluorescence in situ hybridization (FISH), alongside in silico sequence homology analyses against mouse, rat, and human transcriptomes, and validated a custom-designed scrambled (Scr) oligonucleotide -inspired by Holmstrom’s group- as an alternative reporter. Despite the absence of exogenous mimic, all tested cell lines and rat spinal cord samples exhibited reproducible baseline RT-qPCR amplification (Ct = 29) and positive FISH labelling for cel-miR-67-3p, predominantly localized to neuronal cell bodies in spinal cord sections. In agreement, in silico searches revealed multiple endogenous coding and non-coding transcripts sharing substantial sequence similarity with cel-miR-67-3p across mammalian species. By contrast, the custom Scr oligonucleotide -incorporating locked nucleic acid (LNA) and 2′-O-methyl (2′-O-Me) modifications- showed minimal sequence similarity to mammalian transcriptomes and produced no detectable RT-qPCR amplification (Ct > 40) or FISH signal across any of the tested cell lines or spinal cord samples. Together, these results indicate that endogenous cel-miR-67-like sequences can introduce confounding background in direct molecular and spatial delivery assays, whereas the chemically modified Scr sequence provides a specific, background-free control for evaluating miRNA delivery in neural cells and complex tissues such as the spinal cord.

## 1. Introduction

Understanding the intricate and highly regulated gene networks disrupted in pathophysiological processes is essential for developing novel genetic therapies. Over the past decade, nucleic acid interference-based therapies have emerged as promising tools for addressing diverse conditions, including cancer, metabolic disorders, neurodegenerative diseases, and central nervous system (CNS) trauma. Tools such as small interfering RNAs (siRNAs), short hairpin RNAs (shRNAs), and synthetic RNAs work by silencing disease-associated genes, targeting root causes with high specificity, minimal off-target effects, and reduced dosage requirements (Sasso et al. 2022).

Among RNA-based tools, microRNAs (miRNAs) stand out for their endogenous role in regulating mRNA translation. These small non-coding RNAs control over 60% of protein-coding genes and are pivotal in processes such as differentiation, proliferation, and apoptosis (Bartel 2009; Selbach et al. 2008; Sayed and Abdellatif 2011; Su et al. 2015). Dysregulation of miRNAs is linked to numerous pathologies, making them attractive therapeutic targets (Nieto-Diaz et al. 2014; Yunta et al. 2012). More broadly, the clinical success of approved RNA interference (RNAi)-based drugs —such as patisiran (Onpattro), givosiran (Givlaari), lumasiran (Oxlumo), and inclisiran (Leqvio)— underscores the translational potential of RNA therapeutics and continues to drive efforts to bring miRNA-based candidates into the clinic (Scott and Keam 2021; Adams et al. 2018; Rinaldi and Wood 2018; Ray et al. 2017).

Despite their therapeutic potential, miRNA-based strategies face major delivery barriers, including degradation by RNases, poor cellular uptake, and anatomical obstacles such as the blood–brain barrier (Dasgupta and Chatterjee 2021). Effective delivery systems must protect miRNAs, target specific cell populations, enhance cellular uptake, and release functional miRNAs into the cytoplasm (Ban, Kwon, and Kim 2019; Ahmadzada, Reid, and McKenzie 2018). While viral vectors offer high transduction efficiency, non-viral platforms such as polymeric nanoparticles and extracellular vesicles are gaining attention for their safety profile and customizability (D’Souza et al. 2023; Panda and Singh 2023; Soto et al. 2023).

Our research evaluates non-viral delivery systems in a traumatic spinal cord injury (SCI) model (Soto et al. 2023) to administer therapeutic miRNAs that counteract deleterious SCI-induced processes, such as excitotoxicity (Reigada et al. 2019) or programmed cell death (Maza et al. 2020; Muñoz-Galdeano et al. 2024), or promote recovery mechanisms, including neurite outgrowth (Soto et al. 2022) and neural maturation (Barreda-Manso et al. 2023). Optimizing these delivery vehicles requires a reliable miRNA mimic reporter—one that forms stable complexes with the carrier, is readily detectable by molecular and histological assays, and lacks endogenous expression in the recipient biological model.

*Caenorhabditis elegans* miRNA-67-3p (cel-miR-67-3p) is widely used as a negative control in gene silencing studies due to its presumed minimal sequence homology with mammalian miRNAs (Arif et al. 2017; Sun et al. 2017; Pandey et al. 2017; Xin et al. 2012). However, when used as a direct delivery reporter, we observed reproducible non-specific background labeling of cel-miR-67-3p in untransfected mammalian cells and spinal cord tissue.

To overcome this limitation, we evaluated a custom mimic with a scrambled sequence (Scr) —incorporating LNA and 2’-O-Me nucleotide modifications inspired by Holmstrøm’s group (Søe et al. 2011)— as an alternative reporter with minimal transcriptome homology and high detection specificity in neural cultures and spinal cord tissue. In our previous work (Reigada et al. 2019; Barreda-Manso et al. 2021; Soto et al. 2022; Maza et al. 2020; Muñoz-Galdeano et al. 2024), cel-miR-67-3p showed no functional effects on protein expression or reporter vector assays, making it a useful functional control for standardizing and normalizing experimental outcomes (Madadi et al. 2019; Vinuesa, Rigby, and Yu 2009; Wegman and Krylov 2011)

## 2. Materials & Methods

### 2.1. Design of Oligonucleotides and RT-qPCR and FISH Probes

MicroRNA mimics and fluorescent *in situ* hybridization (FISH) probes used in this study were custom-designed based on nucleotide modification strategy described by Holmstrøm et al. (Søe et al. 2011). The specific sequences and nucleotide modifications are provided in Table 1. All oligonucleotide synthesis was performed by Eurogentec (Kaneka Corporation, Seraing, Belgium). These modifications were selected to enhance the stability of the oligonucleotides in cellular environments, to improve their binding specificity to target miRNAs, and minimizing nonspecific binding and background noise.

**Table 1:**
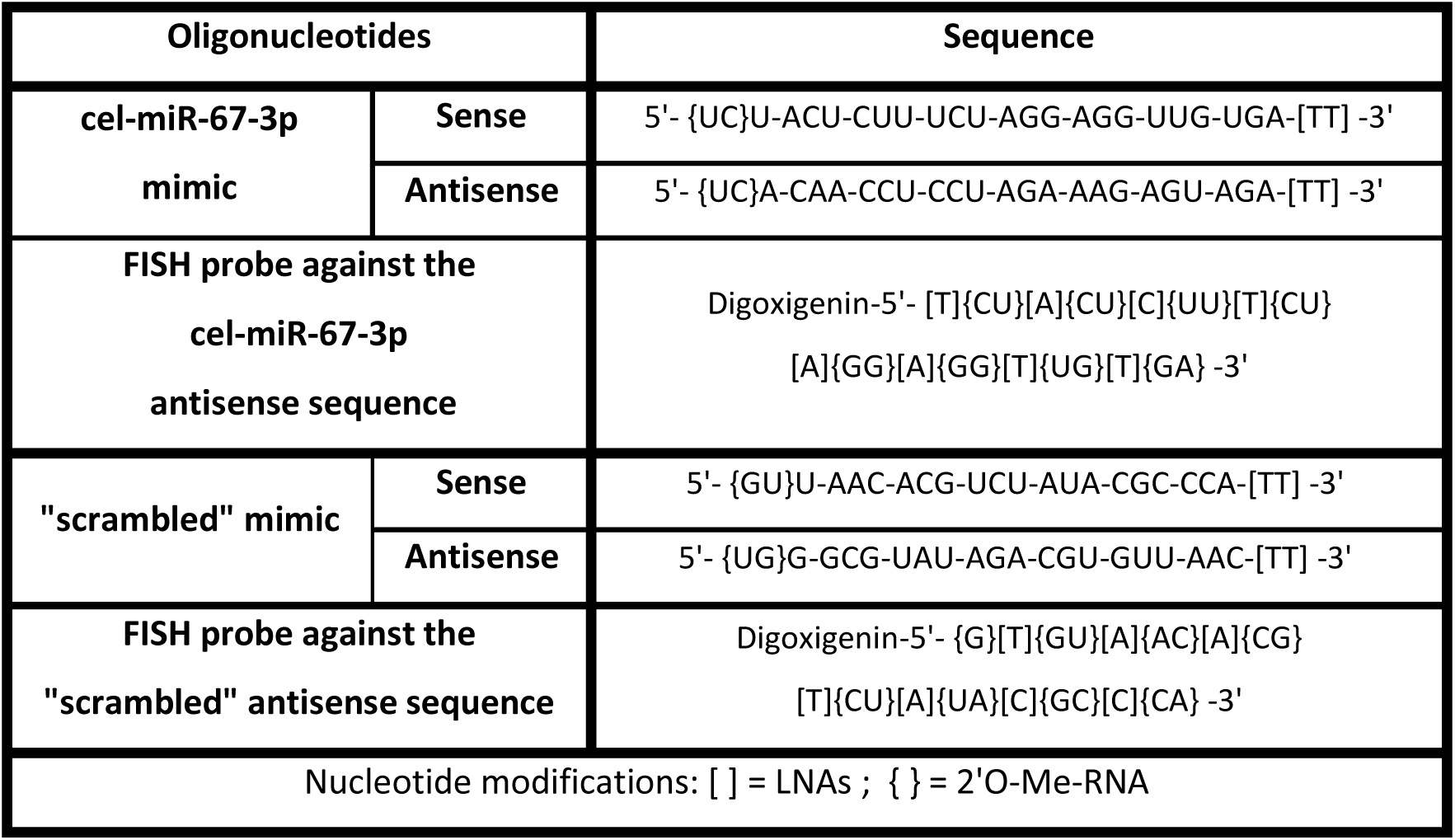
Sequences of miRNA Mimics and FISH Probes Utilized in the Experimental Studies.

The cel-miR-67-3p mimic was designed based on the mature sequence of *Caenorhabditis elegans* miRNA-67-3p (miRIDIAN microRNA Mimic Negative Control #1; MIMAT0000039; Horizon Discoveries, Waterbeach, UK). For its detection, a FISH probe targeting the cel-miR-67-3p antisense sequence was developed.

Additionally, a "scrambled" miRNA mimic (Scr) and a corresponding FISH probe were designed using a randomized sequence and nucleotide modifications described by Holmstrøm’s group (Søe et al. 2011).

For RT-qPCR analysis, miRNA-specific reverse transcription primers and FAM-conjugated probes were synthesized by Applied Biosystems (Fisher Scientific, Waltham, MA, USA). The cel-miR-67-3p assay (catalog #PN4427975) was pre-designed, whereas the Scr probe was custom-designed to match the sequence of the Scr mimic.

### 2.2. Cell Culture Conditions and Maintenance

Neuro2a cells (N2a; cat# CCL-131; RRID:CVCL_0470; American Type Culture Collection (ATCC), Manassas, VA, USA), a mouse neural crest-derived cell line, were grown in Dulbecco’s modified Eagle’s medium (DMEM, Lonza, Basel, Switzerland) supplemented with 10% fetal bovine serum (FBS, Gibco, Fisher Scientific) and 1% penicillin/streptomycin (P/S; Gibco). referred to as "DMEM-N2a medium". C6 rat brain glioma cells (ATCC, cat#: CRL-2266; RRID:CVCL_0194), were grown in RPMI-1640 medium (Gibco) containing 10% FBS, 1% P/S and 1% GlutaMax (Gibco) for glutamine supplementation. For PC12 rat pheochromocytoma cells (ATCC, cat#: CCL-1721; RRID:CVCL_0481), growth media consisted of DMEM supplemented with 10% horse serum (Fisher Scientific), 5% FBS, 1% P/S, 1 mM sodium pyruvate (Gibco), 0.075% sodium bicarbonate (Sigma-Aldrich, Saint Louis, MO, USA), 1% GlutaMax and 1x non-essential amino acids (Gibco). Finally, HeLa cells, a human cervical carcinoma (ATCC, cat#: CCL-2; RRID:CVCL_0030), were grown in DMEM supplemented with 5% FBS, 1% penicillin/streptomycin and 1 % GlutaMax. All cell lines were maintained under standard conditions in a cell culture incubator at 37°C and 5% CO_2_ and a humidified atmosphere. These conditions ensured optimal growth and health of the cell cultures throughout experimentation.

### 2.3. TurboFect-Mediated Transfection

N2a cells were seeded in 24-well plates and transfected upon reaching ∼80% confluence (approximately 2×10⁵ cells per well). For RT-qPCR experiments, cells were plated directly onto the plastic surface of the wells, whereas for FISH assays, 12 mm glass coverslips were placed in each well before cell seeding. Thirty minutes prior to transfection, the growth medium in each well was replaced with 450 µL of fresh DMEM-N2a medium. Transfection was carried out using TurboFect transfection reagent (Fisher Scientific) combined with miRNA mimics to achieve a final concentration of 0.04 µM in serum free DMEM-N2a medium. After 20 min incubation, 50 µL of the transfection mix was added to each well and incubated for 24 hours before downstream analysis.

### 2.4. Collection of Rat Spinal Cord Tissue Samples

Young adult female Wistar rats (3 months old; RRID: RGD_13508588), weighting approximately 200 g, were obtained from the animal facility at the Hospital Nacional de Parapléjicos. Animals were housed in plastic cages under controlled temperature and humidity conditions, maintained on a 12:12 h reverse light/dark cycle, with *ad libitum* access to food and water. All procedures complied with the guidelines of the European Union (Directive 86/609/CEE), the Society for Neuroscience, the NIH Guide for the Care and Use of Laboratory Animals, and the normative R.D. 1201/2005 from the Spanish Ministry of the Environment and the Agriculture Council of Castilla-La Mancha. Approval was obtained from the Hospital Nacional de Parapléjicos Animal Care and Use Committee (approval ID: 153BCEEA/2016). Efforts were made to minimize animal suffering and to reduce the number of animals used.

For RT-qPCR assays, four rats were euthanized via an overdose of sodium pentobarbital (500 mg/kg; Vetoquinol, Alcobendas, Spain) and transcardially perfused with saline buffer. Total RNA was obtained from 1 cm samples, spanning approximately the T8 to T10 segments of the spinal cord, extracted following a laminectomy centered on the T8 vertebra.

For fluorescent *in situ* hybridization (FISH) experiments, four additional rats were transcardially perfused with saline followed by 4% paraformaldehyde (prepared in 0.1 M phosphate buffer, pH 7.4; Fisher Scientific). 1 cm spinal cord samples (T8–T10) were extracted after laminectomy in T8 vertebra. The tissue was fixed in 4% paraformaldehyde at 4°C for 48 hours, then cryoprotected in 30% sucrose (w/v in phosphate buffer; Sigma-Aldrich) until sinking. Samples were embedded in Tissue-Tek O.C.T. compound (Sakura Finetek, Alphen aan den Rijn, The Netherlands) and stored at −80°C until further use. Transverse sections (20 µm thick) were obtained using an HM560 cryostat (Microm GmbH, Neuss, Germany) and mounted onto Superfrost slides (Fisher Scientific). To ensure blinding during subsequent analyses, all samples were coded by a laboratory member uninvolved in the sampling process.

### 2.5. RNA Extraction and miRNA Expression Profiling

Total RNA was extracted from spinal cord and cell culture samples using Qiazol Lysis Reagent (Qiagen, Hilden, Germany) and subsequently purified with the miRNeasy Isolation Kit (Qiagen) following the manufacturer’s protocols (https://www.qiagen.com/us/resources/resourcedetail?id=d9c17dc7-6a0d-4728-9b04-9a6c9bc9e0e3&lang=en). RNA concentration and purity were assessed using an ND-1000 spectrophotometer (NanoDrop Technologies Inc., Wilmington, DE, USA).

For miRNA expression analysis, 10 ng of total RNA was reverse transcribed into complementary DNA (cDNA) using Taqman miRNA-specific primers (Applied Biosystems, Waltham, MA, USA) and the TaqMan Micro-RNA Reverse Transcription Kit (Applied Biosystems). The reverse transcription protocol consisted of three steps: 30 minutes at 16 °C, 30 minutes at 42 °C, and a final step of 5 minutes at 85 °C, performed in accordance with the manufacturer’s guidelines (https://www.thermofisher.com/order/catalog/product/4366596).

Quantitative PCR (qPCR) was performed using the TaqMan 7900HT Fast Real-Time PCR System (Applied Biosystems) and following the comparative ΔΔCt method for relative quantification (https://assets.thermofisher.com/TFS-Assets/LSG/manuals/4364016.pdf). Each reaction included 1× TaqMan Universal PCR Master Mix no AmpErase UNG (Applied Biosystems), a TaqMan miRNA assay-specific FAM-conjugated probe (Applied Biosystems), and the cDNA template. The qPCR thermal cycling protocol comprised an initial step at 95 °C for 10 minutes, followed by 40 amplification cycles of 15 seconds at 95 °C and 1 minute at 60 °C. Data analysis was performed by determining the cycle threshold (Ct) values of the target miRNA.

### 2.6. Fluorescent *In Situ* Hybridization (FISH) for miRNA Localization

FISH staining for cel-miR-67 was performed following an adapted version of the protocol established by Søe et al (Søe et al. 2011). All solutions were prepared using autoclaved H₂O treated with diethylpyrocarbonate (DEPC; 1:1000 dilution in distilled water; Sigma-Aldrich).

For spinal cord sections, samples were thawed and treated for 15 minutes at 37 °C with proteinase K (40 µg/mL; Qiagen) diluted in a buffer containing 40 mM Tris-HCl (pH 7.4, Sigma-Aldrich), 1 mM EDTA (Sigma-Aldrich), and 1 mM NaCl (Sigma-Aldrich). For cell cultures, samples were first fixed in 4% paraformaldehyde solution, followed by permeabilization in PBS-T-DEPC (PBS diluted in H₂O-DEPC with 0.1% Tween 20 (Sigma-Aldrich)). From this point onward, the protocol was identical for both spinal cord sections and cultured cells. To reduce non-specific ionic bindings, samples were incubated in acetylation buffer containing 1.3% (v/v) triethanolamine (Sigma-Aldrich), 0.06% (v/v) HCl (Sigma-Aldrich), and 0.25% (v/v) acetic anhydride (Sigma-Aldrich) for 10 minutes at room temperature (RT). A pre-hybridization step was performed by incubating the samples in 1× hybridization buffer (miRCURY LNA miRNA ISH buffer; Qiagen) for 30 minutes at 65 °C. Hybridization was conducted with cel-miR-67-3p or scrambled (Scr) probes (0.2 µM in 1× hybridization buffer; Eurogentec). The probes were denatured at 80 °C for 4 minutes before application and then incubated with the samples for 1 hour at 65 °C.

Subsequently, the samples were sequentially washed with saline-sodium citrate (SSC; Fisher Scientific) solutions of decreasing concentrations (75 mM, 15 mM, and 1.5 mM) for 3 minutes each at 65 °C, followed by a final wash in 1.5 mM SSC at RT for 3 minutes.

To block non-specific binding, samples were incubated then in blocking buffer (5% horse serum and 1% bovine serum albumin (BSA; Sigma-Aldrich) in PBS-T-DEPC) for 15 minutes at 37 °C. This was followed by incubation with an alkaline phosphatase-conjugated sheep anti-digoxigenin antibody (Roche (Basel, Switzerland), catalog #11093274910; RRID: AB_2734716) for 20 minutes at 37 °C. For signal development, the Vector Blue alkaline phosphatase substrate (Vector Laboratories; Newark, CA, USA) was applied according to the manufacturer’s instructions, and its fluorescence signal was detected at an emission wavelength of approximately 680 nm (excitation ∼500 nm). Finally, the samples were mounted with Fluorescent Mounting Medium (Agilent; Santa Clara, CA, USA) containing 4’,6-diamidino-2-phenylindole (DAPI; Sigma-Aldrich) at a dilution of 1:30,000, and images were acquired using a DM5000B epifluorescence microscope (Leica; Wetzlar, Germany) equipped with Y5 (Vector Blue) and A4 (DAPI) filter cubes.

### 2.7. In Silico Search for Endogenous miRNA-like Sequences

The search for endogenous homologous sequences of cel-miR-67-3p and Scr in the mammalian transcriptome was performed using the Basic Local Alignment Search Tool (BLAST) from the National Center for Biotechnology Information (NCBI; Bethesda, MD, USA). The BLAST search was conducted locally via the NCBI BLAST web server (https://blast.ncbi.nlm.nih.gov/Blast.cgi) utilizing the blastn algorithm. The query sequences were formatted in FASTA for optimal compatibility with the BLAST tool. This methodology ensured the identification of relevant homologous sequences, prioritizing both high specificity and reproducibility in sequence alignment.

### 2.8. Statistical Analysis and Data Management

Data analysis was carried out using Microsoft Excel (Microsoft, Redmond, WA, USA), and graphical representation was performed using GraphPad Prism (version 5.0; GraphPad Software, La Jolla, CA, USA). Results are expressed as the mean ± standard deviation (SD) derived from 2 to 4 independent experiments (n = 2-4). Statistical significance was determined using appropriate tests, with *p*-values < 0.05 considered statistically significant.

## 3. Results

Firstly, we aimed to assess the suitability of cel-miR-67-3p—widely used as a negative control in functional assays of genetic replacement and protein expression regulation— for miRNA delivery studies in neuronal cells. Specifically, we evaluated its detectability and ability to be distinguished from endogenous sequences and miRNAs in cell lines and spinal cord samples.

### 3.1. Detection of Endogenous cel-miR-67-3p–Like Sequences in Neuro-2a Cells and Other Cell Lines by RT-qPCR and FISH

To assess the expression of the cel-miR-67-3p mimic in mouse neuroblastoma Neuro-2a cells, we extracted total RNA from both non-transfected and cel-miR-67-3p-transfected cells and analyzed it via RT-qPCR. cel-miR-67-3p levels were significantly higher in transfected cells (Ct = 21.45) than in non-transfected control cells (Ct = 28.95; T_3_ = 13.66, *p* < 0.001) (Fig. 1A). However, baseline amplification was also observed in the non-transfected control cells.

**Figure 1.**
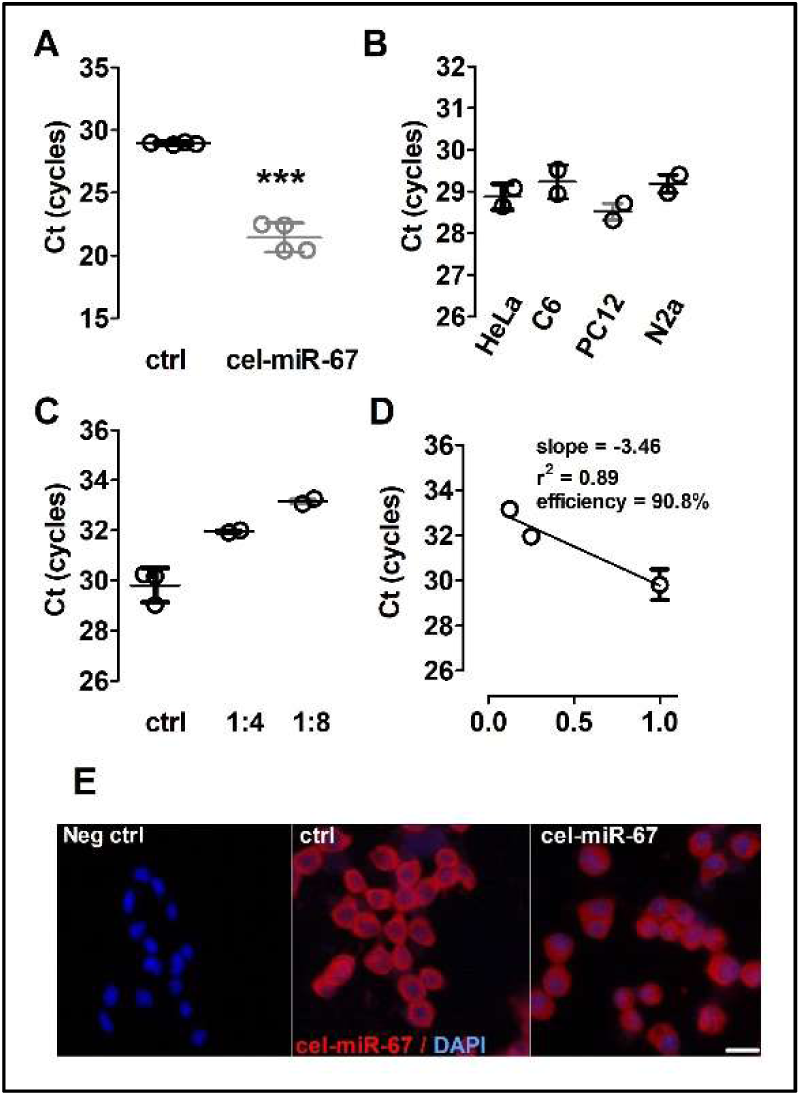
Detection of cel-miR-67-3p in cell line cultures. (**A**) Dot plot showing RT-qPCR cycle threshold (Ct) values for cel-miR-67-3p in RNA samples from non-transfected (ctrl, black symbols) and cel-miR-67-3p-transfected Neuro-2a (N2a) cells (cel-miR-67, gray symbols). Data are presented as mean ± SD from four independent experiments (n = 4). Statistical significance was determined by paired Student’s t-test (*** *p* < 0.001). (**B**) Dot plot showing baseline RT-qPCR amplification (Ct) of cel-miR-67-3p across non-transfected mammalian cell lines: HeLa (human cervical carcinoma), C6 (rat glioma), PC12 (rat pheochromocytoma), and N2a (mouse neuroblastoma). Data are presented as mean ± SD from two independent experiments (n = 2). (**C**) Dot plot showing RT-qPCR Ct values for cel-miR-67-3p in a serial dilution of total RNA from non-transfected N2a cells (undiluted control [ctrl], 1:4, and 1:8 dilutions; mean ± SD, n = 2). (**D**) Linear regression fit of the dilution series assay (undiluted = 1.0, 1:4 = 0.25, and 1:8 = 0.125), showing an apparent amplification efficiency of 90.8% (slope = −3.46, r^2^ = 0.89). (**E**) Representative fluorescence *in situ* hybridization (FISH) images of negative control (without detection antibody anti-digoxigenin; neg ctrl), non-transfected (ctrl) and cel-miR-67-3p-transfected N2a cells hybridized with a cel-miR-67-3p probe (red) and counterstained with DAPI (blue) to visualize nuclei. Scale bar = 10 µm.

To evaluate the amplification behavior of this assay in non-transfected cells, we performed a dilution series using total RNA from non-transfected Neuro-2a cells diluted at 1:4 and 1:8 ratios. Compared with the undiluted control (Ct_Ctrl_ = 29.82 ± 0.33$), amplification decreased in the 1:4 dilution (Ct_1:4_ = 31.96 ± 0.04; ΔCt = 2.14, n = 2, corresponding to a 4.41-fold decrease) and in the 1:8 dilution (Ct_1:8_ = 33.17 ± 0.11; ΔCt = 3.35, n = 2, corresponding to a 10.19-fold decrease) (Fig. 1C). Linear regression across these dilutions yielded a slope of −3.46 ± 0.52, r^2^ = 0.89, and an apparent RT-qPCR efficiency of 90.8% (Fig. 1D).

To test whether baseline amplification occurred in other cell types and species, we performed RT-qPCR on RNA from HeLa, PC12, C6, and N2a cells. Amplification was detected across all four cell lines, with Ct values of 28.87 ± 0.21 (HeLa), 28.52 ± 0.28 (PC12), 29.23 ± 0.20 (C6), and 29.19 ± 0.21 (N2a) (Fig. 1B), showing consistent baseline detection across different species and cell types.

At the single-cell level, fluorescence in situ hybridization (FISH) detected fluorescent signal in both cel-miR-67-3p-transfected N2a cells and non-transfected control N2a cells at visually comparable levels (Fig. 1E).

### 3.2. Endogenous Expression of cel-miR-67-Like Sequences in Rat Spinal Cord Tissue

To determine whether cel-miR-67-3p signal is also detected in neural tissue, we analysed rat spinal cord samples by RT-qPCR and FISH. RT-qPCR of total RNA from rat spinal cord yielded amplification with a mean Ct of 29.08 ± 0.34 (n = 4) (Fig. 2A).

**Figure 2.**
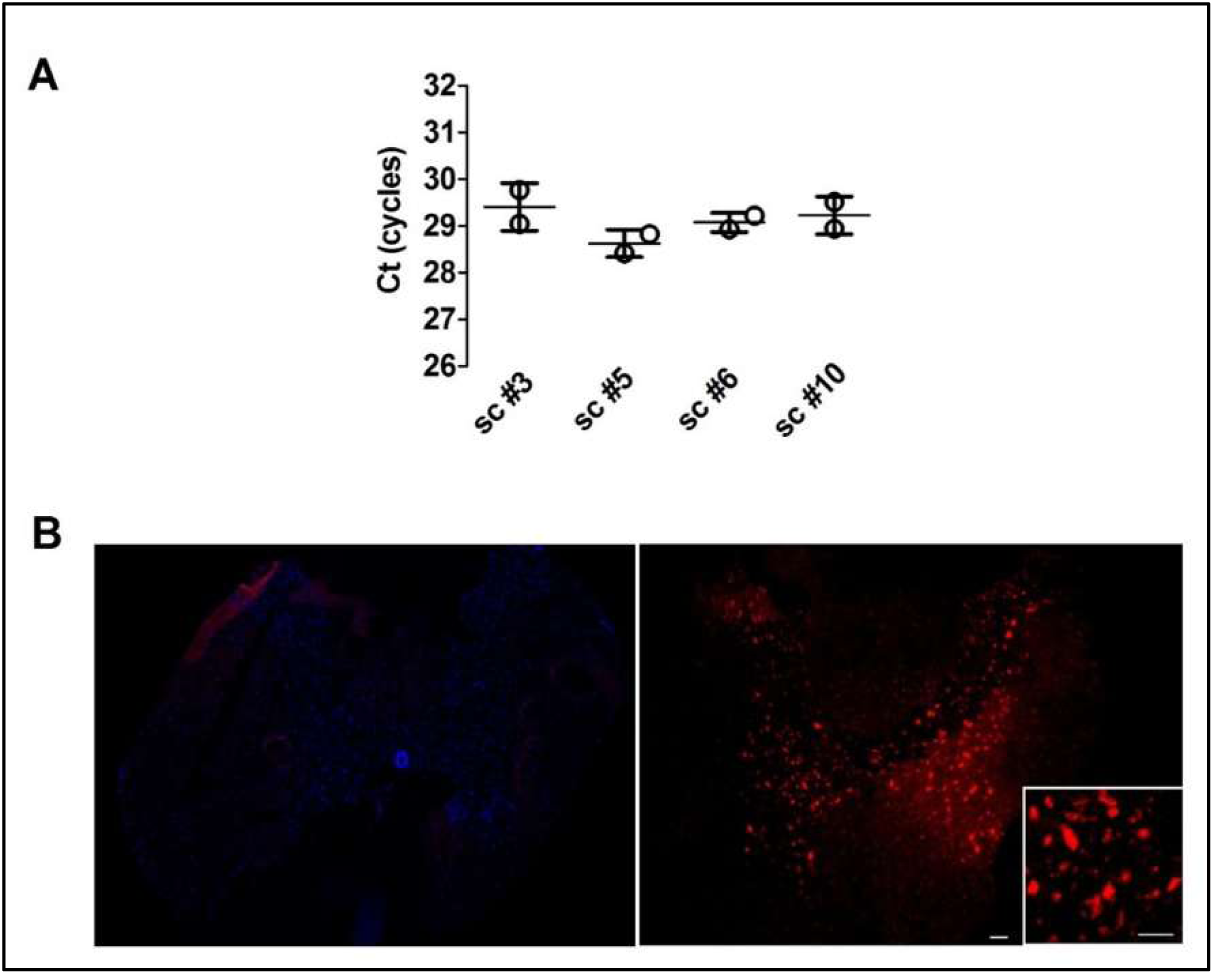
Detection of cel-miR-67-3p in rat spinal cord tissue. (**A**) Dot plot showing RT-qPCR amplification cycle thresholds (Ct) for cel-miR-67-3p in total RNA extracted from thoracic spinal cord segments of four control rats (sc#3, sc#5, sc#6, and sc#10). Data represent the mean ± SD from two technical measurements per animal. (**B**) Representative fluorescence *in situ* hybridization (FISH) images of transverse spinal cord sections from control rats hybridized with a cel-miR-67-3p probe (red). The main panel was acquired with a 5× objective (scale bar = 100 µm), and the inset was acquired with a 20× objective (scale bar = 50 µm). Fluorescent signal is localized within the spinal cord gray matter, predominantly in neuronal cell bodies.

In transverse rat spinal cord sections, FISH staining showed localized fluorescent signal within the tissue, predominantly visible in neuronal cell bodies (Fig. 2B).

### 3.3. "In Silico" Identification of Homologous cel-miR-67-Like Sequences in Mammalian Transcriptomes

Using BLAST and miRBase (RNAcentral) searches, we searched for endogenous sequences sharing sequence similarity with cel-miR-67-3p across mouse, rat, and human transcriptomes.

In mouse (*Mus musculus*), BLAST identified 87 sequences with up to 17 consecutive matching nucleotides to the 22-nucleotide cel-miR-67-3p sequence (approximately 77% identity). miRBase analysis identified sequence similarity with mouse miRNAs including mmu-miR-6372 (13/22 nucleotides, 59% identity) and mmu-let-7c (11/22 nucleotides, 50% identity), as well as 18 long non-coding RNAs (lncRNAs), five of which showed over 65% similarity, along with other transcripts (Table 2). In rat (*Rattus norvegicus*), BLAST identified more than 100 protein-coding RNA sequences with up to 91% identity (20/22 nucleotides), and 7 lncRNAs or related transcripts showed greater than 75% similarity, including rno-miR-628 (17/22 nucleotides, 77% identity) (Table 2). In human (*Homo sapiens*), BLAST and miRBase searches identified over 100 and 21 sequences, respectively, with alignments reaching up to 17/22 nucleotides and identities above 75% (Table 2).

**Table 2:** Endogenous cel-miR-67-like sequences in mammalian transcriptome.

| **Species** | **Tools** | **Significative Homologous Sequences** | **% Identity** |
|---|---|---|---|
| ***Mus musculus*** | BLAST | Tp53i11 | 77% |
|  |  | Pidd1 | 77% |
|  |  | Amotl1 | 77% |
|  | RNA central (21) (miRBase) | lncRNA NONMMUT116766.1 | 68% |
|  |  | lncRNA NONMMUT116767.1 | 68% |
|  |  | lncRNA NONMMUT116763.1 | 68% |
|  |  | lncRNA NONMMUT116762.1 | 68% |
|  |  | lncRNA NONMMUT116765.1 | 68% |
|  |  | mmu-miR-6372 | 59% |
|  |  | mmu-let-7c | 50% |
| ***Rattus norvegicus*** | BLAST | keratin-associated protein 10 | 91% |
|  |  | Cdkl5 | 86% |
|  |  | Pidd1 | 77% |
|  | RNA central (21) (miRBase) | lncRNA NONRATT009820.2 | 82% |
|  |  | lncRNA NONRATT013020.2 | 82% |
|  |  | lncRNA NONRATT023047.2 | 73% |
|  |  | rno-miR-628 | 77% |
| ***Homo sapiens*** | BLAST | DTWD1 | 73% |
|  |  | LUM | 73% |
|  | RNA central (21) (miRBase) | HB859730.1:1..24:misc_RNA.1 | 95% |
|  |  | lnc-AMZ-8:1 | 82% |
|  |  | Reno1 | 82% |

### 3.4. Development and Validation of a Custom Scrambled Probe for Enhanced Specificity in Molecular Assays

To evaluate an alternative control sequence, we examined a custom "scrambled" (Scr) oligonucleotide engineered with LNA and 2’-O-Me nucleotide modifications based on Holmstrøm et al. (Søe et al. 2011) (Table 1).

*In silico* searches for Scr in *Mus musculus, Rattus norvegicus, and Homo sapiens* transcriptomes returned 97, 95, and 97 BLAST hits, respectively, with maximum matches of 62% in mouse (Kctd16, TUG1, Arsb; 13/21 positions) and rat (Notch2, Ankrd34a; 13/21 positions) and 57% in human (DCUN1D5, TASOR, ACP7; 12/21 positions). miRBase searches showed up to 52% identity with two mouse miRNAs (mmu-mir-669l and mmu-mir-669h) and no matching miRNAs in rat or human (Table 3).

**Table 3:** Endogenous Scr-like sequences in mammalian transcriptome.

| **Species** | **Tools** | **Significative Homologous Sequences** | **% Identity** |
|---|---|---|---|
| *Mus musculus* | BLAST | Kctd16 | 62% |
|  |  | TUG1 | 62% |
|  |  | Arsb | 62% |
|  | miRBase (2) | mmu-miR-669l | 52% |
|  |  | mmu-miR-669h | 52% |
| *Rattus norvegicus* | BLAST | Notch2 | 62% |
|  |  | Ankrd34a | 62% |
|  | miRBase (0) | - | - |
| *Homo sapiens* | BLAST | DCUN1D5 | 57% |
|  |  | TASOR | 57% |
|  |  | ACP7 | 57% |
|  | miRBase (0) | - | - |

By RT-qPCR, no amplification (Ct > 40, n.d.) was observed for Scr across N2a, PC12, HeLa, and C6 cells (Fig. 3A) or across the four rat spinal cord samples (Fig. 3C). Similarly, FISH assays with the Scr probe produced no detectable staining in non-transfected N2a cells (Fig. 3B) or rat spinal cord sections (Fig. 3D).

**Figure 3.**
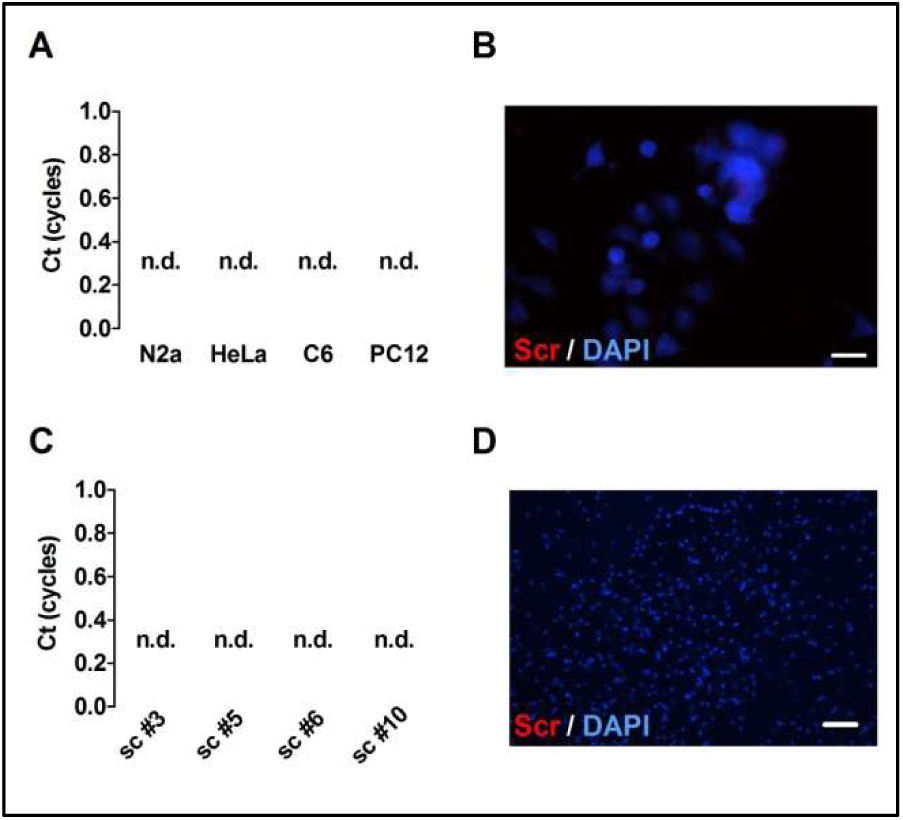
Evaluation of the custom scrambled (Scr) sequence in cell lines and rat spinal cord tissue. (**A**) Dot plot showing RT-qPCR amplification results for the Scr sequence in total RNA from non-transfected N2a, HeLa, C6, and PC12 cell lines across three independent experiments (n = 3). No amplification was detected in any sample (n.d., not detected; Ct > 40). (**B**) Representative fluorescence in situ hybridization (FISH) image of non-transfected N2a cells hybridized with the Scr probe (red) and counterstained with DAPI (blue). Scale bar = 10 µm. (**C**) Dot plot showing RT-qPCR amplification results for the Scr sequence in total RNA from thoracic spinal cord segments of four control rats (sc#3, sc#5, sc#6, and sc#10; n.d., not detected; Ct > 40). (**D**) Representative FISH image of a transverse rat spinal cord section hybridized with the Scr probe (red) and counterstained with DAPI (blue). Scale bar = 100 µm.

## 4. Discussion

This study was conceived to address a practical bottleneck in nucleic acid delivery and miRNA therapeutics—particularly in neural cells and traumatic spinal cord injury (SCI) models—where reliable transfection and delivery reporters are needed to evaluate vehicles without confounding endogenous signals. Specifically, we aimed to evaluate whether the widely used *Caenorhabditis elegans* miRNA mimic cel-miR-67-3p can serve as an unambiguous reporter of miRNA delivery in mammalian systems and to validate a custom-designed scrambled (Scr) oligonucleotide as an alternative. Our results show that cel-miR-67-3p assays generate reproducible baseline signals across mammalian cell lines (N2a, HeLa, PC12, and C6) and rat spinal cord tissue in both RT-qPCR and FISH, accompanied by in silico sequence matches in mammalian transcriptomes, whereas the custom Scr sequence exhibits low sequence similarity and remains undetectable (Ct > 40 and no specific FISH labelling) across the same samples.

Contrast with prior assumptions on cel-miR-67-3p and transcriptomic specificity. Prior literature and commercial specifications commonly treat cel-miR-67-3p as an inert sequence with negligible identity to mammalian small RNAs, marketing it as "cel-miR-67 confirmed to have minimal sequence identity with miRNAs in human, mouse, and rat" (https://horizondiscovery.com/en/gene-modulation/knockdown/controls/products/miridian-microrna-mimic-negative-control-1). However, our current *in silico* searches (Table 2) and experimental data challenge the assumption that cel-miR-67-3p is silent in direct sequence-based detection assays across mammalian transcriptomes. Rather than being restricted to canonical miRNA seed or mature matches alone, endogenous coding and non-coding transcripts in mouse, rat, and human share partial sequence similarity with cel-miR-67-3p, providing a plausible explanation for the baseline RT-qPCR amplification (Ct = 29) and FISH signal observed in untransfected cells and spinal cord tissue. Consequently, it cannot be assumed to be free of background noise when used as a direct reporter of mimic delivery, which can complicate quantification and lead to inaccurate estimates of delivery efficiency.

Comparison of detection platforms and molecular sources of baseline signal. Existing methods for tracking miRNA delivery or activity include luminescent and fluorescent reporter vectors that respond to changes in miRNA levels (Katakowski et al. 2010) (Beillard et al, 2012), as well as direct molecular and spatial readouts such as RT-qPCR and FISH. While reporter vectors infer delivery indirectly through downstream target regulation, RT-qPCR and FISH directly probe sequence presence or localization, making them highly sensitive to background interference if probe specificity is incomplete (Madadi et al. 2019; Vinuesa, Rigby, and Yu 2009; Wegman and Krylov 2011). Comparing both techniques in our data highlights how differences in assay sensitivity and chemistry shape result interpretation: because FISH is less sensitive and less quantitative than RT-qPCR—which relies on exponential amplification and a broader dynamic range—endogenous background in non-transfected cells can appear visually comparable to transfected cells under fluorescence microscopy. Furthermore, whereas stem-loop RT-qPCR depends on reverse transcription primers recognizing the exact 3’ terminus of mature small RNAs (Chen et al. 2005), FISH probes can hybridize to internal complementary regions. Thus, internal sequence homology with abundant mRNAs or lncRNAs can account for FISH hybridization directly, whereas contributions to baseline RT-qPCR amplification (Ct = 29) would likely require processed or degraded RNA fragments exposing compatible 3’ ends, partial cross-reactivity with endogenous mature miRNAs, or low-level non-specific primer–probe interactions in complex mammalian RNA extracts.

Methodological considerations in baseline and spatial characterization. Evaluating baseline signal also requires distinguishing true concentration dependence from technical artifacts. In our non-transfected N2a dilution series, caution is warranted due to the small sample size, the limited number of dilution steps, and higher technical variability at elevated cycle numbers, all of which can shift observed fold changes and affect regression linearity; even so, the consistent reduction in signal upon dilution indicates that amplification responds to RNA input rather than representing a purely fixed, input-independent offset. In addition, the predominance of cel-miR-67-3p FISH signal in spinal cord neuronal cell bodies demonstrates that endogenous background can reproduce cell-type–enriched patterns if untransfected or non-treated controls are not carefully benchmarked.

Benchmarking alternative controls and validating the modified Scr oligonucleotide. Previous studies have explored alternative negative controls to limit cross-reactivity and non-specific effects, including non-mammalian miRNAs such as cel-miR-239b (https://horizondiscovery.com/en/gene-modulation/knockdown/controls/products/miridian-microrna-mimic-negative-control-2), commercial mimics (such as miRVana and Mission), and custom scrambled sequences designed to reduce sequence alignment with endogenous transcripts (Caglayan, Hansen, and Snir 2023; Søe et al. 2011). Building on prior chemical modification strategies—specifically LNA and 2’-O-Me nucleotides known to enhance duplex stability, nuclease resistance, and hybridization properties (Kloosterman et al. 2006; McTigue, Peterson, and Kahn 2004; Majlessi, Nelson, and Becker 1998; Søe et al. 2011; Kierzek et al. 2005) (Fabiani and Gait 2008)—our Scr oligonucleotide combines low sequence similarity to mammalian transcriptomes (Table 3) with absence of detectable signal in RT-qPCR (Ct > 40) and FISH across all tested cell lines and rat spinal cord samples. This minimal sequence similarity reduces the likelihood of off-target regulation of endogenous mRNAs (Jackson et al. 2003); moreover, in agreement with this design, our previous studies using this Scr mimic in neural cells and spinal cord models demonstrated no detectable biological or functional effects on protein expression, cell viability, or reporter vector readouts (Reigada et al. 2019; Barreda-Manso et al. 2021; Soto et al. 2022; Maza et al. 2020; Muñoz-Galdeano et al. 2024). Taken together, comparing prior assumptions with our experimental and in silico findings shows that pairing sequence-level screening with empirical RT-qPCR and FISH validation provides a more reliable control strategy for miRNA delivery studies in neural cells and complex tissues such as the spinal cord.

## 5. Conclusions

In alignment with our goal of evaluating the specificity of cel-miR-67-3p against endogenous mammalian sequences and validating an alternative control for miRNA delivery studies in neural models, our findings demonstrate that while cel-miR-67-3p transfection markedly increases RT-qPCR signal in N2a cells, reproducible baseline amplification and FISH signal are also present in non-transfected cells across multiple mammalian cell lines (N2a, HeLa, PC12, and C6) and in rat spinal cord tissue, accompanied by in silico sequence matches across mouse, rat, and human transcriptomes. Because these endogenous cel-miR-67-like sequences or cross-reactive RNAs are present in mammalian samples, cel-miR-67-3p can introduce confounding signal in direct molecular and spatial assays, limiting its reliability as an unambiguous reporter of exogenous mimic delivery. By contrast, the LNA- and 2’-O-Me-modified Scr oligonucleotide evaluated in this study showed minimal sequence similarity to mammalian transcriptomes and produced no detectable RT-qPCR amplification or FISH signal across all tested cell lines and rat spinal cord samples.

Consequently, cel-miR-67-3p should be used with caution as a delivery reporter in mammalian cells and neural tissues, whereas the Scr oligonucleotide provides a specific, background-free alternative for evaluating miRNA delivery systems—particularly in complex biological models such as the spinal cord. Taken together, these findings underscore the necessity of rigorous sequence and assay validation when selecting control mimics for miRNA research.

